# Increased aphid fecundity compensates for a microbially-mediated ecological trap

**DOI:** 10.64898/2026.12.17.774936

**Authors:** Zahavah Rojer, Kathryn L Herr, Griffin L Patel, Tory A Hendry

**Affiliations:** Department of Microbiology, Cornell University, Ithaca, New York, USA

## Abstract

Plants create habitat for both bacteria and insects, bringing these organisms together into interactions that are poorly understood. *Pseudomonas*, common bacteria on plants, can influence the survival and behavior of herbivorous aphids. Some *Pseudomonas* can infect and kill aphids. Aphids can avoid virulent strains on plants, which could be adaptive. However, it is unclear if *Pseudomonas* on plants therefore influence aphid dispersal, and ultimately aphid fitness. We tested the effects of diverse *Pseudomonas* on dispersing aphids and found that *Pseudomonas* could deter winged (alate) aphids from potential host plants. Surprisingly, some bacterial isolates were attractive and caused 70% of aphids to select plants. Attractive isolates were highly pathogenic to aphids, indicating that attraction to these bacteria is likely not adaptive. Instead, our results suggest that this behavior is due to underlying sensory biases, as attractive bacteria were previously shown to produce green fluorescence, a color known to attract dispersing aphids. We hypothesized that attractive bacteria could create ecological traps: environments that are attractive but reduce an individual’s fitness. After exposure to attractive, pathogenic *Pseudomonas* on plants, alate aphids had significantly reduced survival but also experienced an immediate and transient increase in fecundity. This fecundity increase compensated for reduced survival, with exposed aphids producing a similar mean number of offspring as control aphids. Some *Pseudomonas* can therefore create ecological traps by attracting aphids, but aphids can adjust fecundity rates to compensate for this reduced fitness. This work shows the complexity and importance of bacterial effects on aphid ecology.

**Significance:** *Pseudomonas* are widespread and abundant bacteria on plants, where they can be highly infective and virulent to herbivorous pest aphids. This raises the question of how aphids defend against these common and deadly pathogens. Previous work suggested that avoiding virulent *Pseudomonas* on plants could be adaptive for aphids. Here we show that aphid behavioral responses to *Pseudomonas* are likely driven by underlying sensory biases, not adaptive avoidance. Aphids are attracted to some *Pseudomonas*, despite their high virulence, creating ecological traps. However, we also find that aphids can mitigate the effects of virulent *Pseudomonas* through fecundity compensation. This work shows that *Pseudomonas* on plants can influence aphids in diverse ways, and that aphids can protect themselves with their high reproductive potential.

## Introduction

The phyllosphere, the above ground parts of plants, hosts diverse bacterial and insect communities (1–3). The multipartite interactions of these organisms can have important consequences for the health of plants and insects (4–8). Bacteria in the genus *Pseudomonas* (pseudomonads) are diverse and ubiquitous phyllosphere residents (3, 9–12) and can lethally infect aphids (13–15), which are major agricultural pest insects (16–18). Pseudomonads can also influence the feeding behavior of pea aphids (*Acyrthosiphon pisum*), with some strains causing immature aphid nymphs to avoid leaves with epiphytic (leaf surface) bacterial populations (19). Plant-associated pseudomonads therefore have the potential to influence which plants aphids infest. However, previous work focused on aphid nymph movements among the leaves of one host plant, not aphid dispersal to new host plants. It remains unknown whether pseudomonads influence aphid dispersal to, and fitness on, new host plants.

Aphid dispersal is ecologically and agriculturally important because aphids are major vectors of plant pathogens, capable of carrying diverse plant viruses over long distances to new host plants (18). Adult, winged dispersing aphids (alates) are the main dispersing life stage and they find new host plants using visual and olfactory cues (20, 21). After landing on a potential host plant, alate aphids probe plant tissue, penetrating with their mouthparts (stylets) to acquire information on plant nutrient content and defense (22). If the plant is found suitable, alates then select it for settling, wherein they begin feeding and reproduction (22–24). Once settled, alate aphids clonally produce around five offspring (nymphs) per day, which can lead to large population expansions (25, 26). The factors that influence how dispersing aphids choose new plants can therefore have profound consequences for plant health, as even a single aphid choosing a plant can lead to viral infection and large pest infestations (6, 17, 27). Since pseudomonads influence aphid nymph feeding behavior (19), they may also affect alate dispersal, plant pathogen vectoring, and pest population densities. However, alate aphids can make different feeding decisions than aphid nymphs (20), and so aphid dispersal to new plants may not be influenced by bacterial cues in the same way as nymph movement on a plant.

One common trait of pseudomonads is that they produce fluorescent compounds which absorb ultraviolet (UV) light and reemit it as visible light (28–30). Previous work found that this natural fluorescence can influence aphid behavior (19). Specifically, pea aphid nymphs avoided epiphytic *Pseudomonas* strains whose fluorescent emissions shifted the color of leaves to have higher blue intensity (19). Blue fluorescence was due to production of pyoverdine, a secreted iron scavenging molecule that is commonly made by pseudomonads. However, pseudomonads can produce diverse colors of fluorescence (9), and it is unclear if other fluorescence colors can also influence aphid behavior. For example, bacterial lineages related to *Pseudomonas fluorescens* are common on plants and can produce more green-colored fluorescence, but have not been tested for effects on aphid behavior (9).

Previous work found that avoidance of pseudomonas fluorescence would be adaptive for aphids. The extent of avoidance was positively correlated with how virulent to aphids a *Pseudomonas* isolate was, suggesting that aphids may avoid pyoverdine fluorescence if it is a cue for the presence of pathogenic pseudomonads (19). Consistent with this, aphid avoidance of leaves with virulent *Pseudomonas* strains lowered aphid nymph infection rates (19). However, this behavior could also be due to underlying sensory biases and unrelated to selection by bacterial pathogens. Aphids are attracted to longer wavelengths of light (e.g. yellow, orange, and green) and typically avoid shorter wavelengths such as blue and ultraviolet (20, 21), consistent with the avoidance of blue fluorescence seen previously. Pseudomonads producing green-biased fluorescent emissions present an opportunity to test whether aphid responses to bacterial fluorescence are adaptive or due to sensory biases. Green-fluorescent isolates can be highly virulent to aphids (9), and should therefore be avoided if this behavior is a selected trait.

Here we tested whether fluorescent pseudomonads could influence dispersal behavior of alate aphids, how diverse fluorescent emission colors influence aphid behavior, and how bacterially induced behavioral choices ultimately impact aphid fitness after settlement on new host plants. We first tested a diverse range of pseudomonads, representing lineages commonly found on plants, for their ability to influence host plant selection by alate pea aphids. These bacteria produced a range of fluorescent emissions in culture, including both green- and blue-biased fluorescence, allowing us to test behavioral responses to these fluorescence colors. In these assays we identified an isolate, *P. paralactis* #220, that was attractive to aphids and is also highly virulent to aphids (9). We hypothesized that if attractive *Pseudomonas* are pathogenic to aphids they could create ecological traps—environments that are attractive to animals but reduce their fitness (31, 32). We therefore measured alate survival and reproduction after exposure to attractive strains on plants, assessing whether attractive, virulent pseudomonads could decrease aphid fitness and thus create an ecological trap. These experiments assessed how common plant-associated *Pseudomonas* can influence not just the behavior of aphids, but also the fitness of aphids as they disperse between plants.

## Materials and Methods

### Insect rearing

Pea aphids were reared in the lab on fava bean (*Vicia faba*) plants at 21°C and a long-day light cycle (light:dark 16:8 hours) to maintain parthenogenic reproduction. Aphid clone CWR09/18 was used for all experiments. This clone was collected by Angela Douglas in Freeville, NY, United States in 2009 and does not contain any endosymbionts other than the obligate symbiont *Buchnera aphidicola* (33). Alates were generated by allowing aphids to reproduce to high densities and limiting fresh fava plant availability. Alate aphids were collected from the inside tops of the rearing cages, meaning that they were actively trying to disperse and were likely newly molted alate adults (22).

### Aphid behavior experiments

We tested if fluorescent pseudomonads could influence the behavior of alate aphids, the ecologically important life stage that typically colonizes new plants. To address this question, we performed two types of experiments: across-strain assays testing diverse bacterial isolates and low-inoculum assays testing one isolate applied to plants at a lower density. For across-strain assays, we tested eight diverse *Pseudomonas* isolates that produced a broad range of fluorescent spectra in culture, based on a previous survey of phyllosphere pseudomonad fluorescence (9) (Table S1). These isolates were chosen to include both blue-biased emitters, previously shown to be avoided, and green-biased emitters, which have not been assessed. A strain previously shown to deter aphids in experiments (B728a) (19) was included as a positive control, resulting in a total of nine test isolates in across-strain assays. Strain #220 was used for subsequent low-inoculum assays because in across-strain assays it was found to attract aphids. We therefore tested if this pattern held when bacteria were present at an ecologically realistic density.

To set up choice assays, bacterial cultures were grown in King’s B (KB) media at 28°C for ∼18 hours and were centrifuged to pellet cells. Pellets were washed twice with 10mM MgCl_2_ (buffer) before adjusting the bacterial suspension to a standard inoculum density. For assays comparing across strains, an OD_600_ of 1.0 (± 0.02) was used for inoculation, whereas low-inoculum assays used a more ecologically realistic inoculum of OD_600_ of 0.2 (± 0.01). Bacterial suspensions were sprayed onto two-week-old fava plants as described in Smee and Hendry (7). Within the behavior experiments we confirmed bacterial growth on leaves by sampling test plants that were sprayed and incubated concurrently with choice plants, covered with a perforated plastic bread bag to protect against aphid infestation. After 24 of incubation, ten leaf disks were sampled from across three test plants and placed in 10 mM MgCl_2_ buffer. Disks were then sonicated for ten minutes and briefly vortexed to dislodge epiphytic bacteria. Serial dilutions of this suspension were plated onto KB media supplemented with the antifungal nystatin (35 μg/mL) and the resulting colonies were counted. Average CFU density ranged from 3.28 x 10^2^ to 3.93 x 10^5^ CFUs across ten leaf disks (a total area of 2.58 cm^2^) with an OD_600_ of 1.0 inoculation, and 1.60×10^4^ to 2.90×10^5^ CFUs per 10 leaf discs with an OD_600_ of 0.2 inoculation, representing ecologically relevant densities (7, 34).

Once dry, plants were placed on the floor of a fully sealed 180 x 92 x 92 cm clear plastic greenhouse tent kept at 22 ± 2°C and 85 ± 10% relative humidity under a 16:8 hour day night light cycle. Full spectrum cool blue fluorescent grow lights were suspended ∼40 cm above each tent. No natural light was used in experiments and supplemental UV light was provided in the form of two 60 W fluorescent blacklight bulbs (Adkins Professional lighting) per tent. We previously found this set up to be more similar to natural sunlight than full spectrum bulbs alone (19). Treated plants, either bacterial or control treatment, were randomly arranged in matrices within greenhouse tents: six plants per treatment for across-strain assays, five per treatment for low-inoculum #220 assays. Each tent received either 60-100 alates (across-strain assays) or 50-80 alates (low-inoculum assays), introduced via petri dishes at two equally spaced points hung 20 cm above plants. Alates were therefore forced to fly to plants and could choose to land on plants treated with either the bacterial suspension or the buffer. Experiments were replicated five times for each isolate except for the positive control strain B728a, which was replicated three times.

To assess aphid choice in response to visual cues, which would be influenced by fluorescence, the number of alates which had selected each plant were counted at 24 hours. This provided enough time for alates to have selected plants using visual information, but limited the potential for aphids to change hosts due to other plant factors. Pea aphids typically feed on the undersides of leaves or apical growing tips of plants. They can be difficult to accurately count on apical tips where they lodge between leaf buds and fall off plants easily when disturbed. We therefore limited plant disturbances by only counting alates which were feeding on fully grown leaves or visible stem locations. Alates that did not settle onto a plant within 24 hours, or were born on plants during the experiment, did not participate in the choice experiment and were therefore not counted. Only replicates with ≥9 alates (across-strain assays) or ≥25 alates (low-inoculum assays) settling per plant were included. On average, 34 alates participated in each replicate across-strain experiment, with a standard deviation of +/- 17 aphids (Fig. S1), and 37 alates participated in each replicate low-inoculum experiment, with a standard deviation of +/- 11 aphids.

To assess the potential for an attractive *Pseudomonas* strain to create an ecological trap for aphids, we used the behavioral experiment set up described above allowing aphids to choose host plants, which they were then restricted to in order to assess fitness. Plants were sprayed with low inoculum, OD_600_ of 0.2 suspensions of the attractive strain *P. paralactis* #220 or control buffer. After alate aphids were counted at 24 hours, all plants were covered with a perforated plastic bread bag and secured with a rubber band to prevent further movement of aphids from plant to plant. The plants were then returned to their original positions in the tent to continue aphid exposure to bacteria, or control treatment, on their chosen plants.

Five days from the start of the experiment plants were removed to count alates and nymphs. Five alates from each treatment group were sampled for *Pseudomonas* infection following a protocol based on that in (7). Alates were homogenized by beating with 2-4 ceramic beads (2.5 mm) in 100 μL of 10 mM MgCl_2_. After this, 50 μL of the suspension was spread onto KB plates with ampicillin (50 μg/mL) and nystatin (35 μg/mL) to select for *P. paralactis* #220. Aphids were categorized as infected if five or more CFUs were recovered (ten CFUs per individual aphid), a dosage previously found to be sufficient for infection (26).

### Aphid fitness experiments

Consistent with previous work (7), we detected *Pseudomonas* infection in alates after five days on #220-treated plants, but aphid mortality was not significant. We therefore tested the effect of #220 on aphid survival and reproduction on plants over a period of eleven days. Alate aphids were enclosed with fava plants treated with either a suspension of #220 (OD_600_ = 0.2) or control buffer. Approximately 30 alate aphids were added to the base of a two-week old plant and enclosed with a perforated plastic bread bag and incubated as above. Eleven days is sufficient time for nymphs born during the experiment to reach adulthood and begin reproducing. To be sure that all nymphs born in the experiment were the offspring of the original adults, original alate adults were transferred to new plants five days into the experiment, well before any of their offspring reached adulthood. At the five-day transfer point, the plants were removed from the tents and alates and nymphs were counted. Original alates in each group were then transferred from each plant to the base of a new, unsprayed 2-week-old plant and covered with a perforated plastic bread bag. Covered plants were incubated under the same conditions for an additional six days. After a total of eleven days, surviving alates and nymphs were counted. Only experimental replicates with less than 25% alate mortality on the control were included in the final analysis, three replicates in total.

### Aphid fecundity experiments

Aphids can increase fecundity in response to infection, a phenomenon known as fecundity compensation (25, 26, 35). To determine if fecundity compensation was taking place in response to an attractive, pathogenic *Pseudomonas*, we tracked individual alate fecundity over two weeks after #220 exposure. This experiment followed the fitness experiment above with minor modifications. Alate aphids were added individually to the base of each plant, with a total of 20 plants in each treatment (#220 or buffer control). After seven days (exposure end), plants were removed from the tents to measure alate survival and count nymphs. Surviving alates were then transferred individually to new, unsprayed 2-week-old plants and incubated for an additional six or seven days. After a total of 13-14 days (experiment end), surviving alates and nymphs were counted. The approach of recording aphid survival and reproduction at two time points rather than daily was chosen because assessing alate survival and fecundity *in planta* is disruptive to pea aphids and could influence our measures of survival and fecundity. Experiments were replicated four times for seven days (the exposure end period), and three of these replicates were continued until 13-14 days. In statistical analyses we accounted for whether replicate identity was a significant variable for aphid survival or fecundity. Replicate was not a significant effect in the model for survival (Likelihood Ratio Test; LR = 0, p = 0.50) or fecundity (Likelihood Ratio Test; LR = 0.011, p = 0.459) for the data at experiment end, indicating that the one-day variation in duration of this time period did not influence our conclusions.

### Statistical analysis – Aphid behavioral experiments

All statistical analyses were conducted in R version 4.4.0 (36). For behavioral assays, aphid preference was calculated as the percentage of aphids that selected control plants per replicate tent (sum of aphids feeding on control plants divided by sum of total aphids observed). Our null expectation was that 50% of aphids should choose control treated plants. We define altered aphid behavior to mean that significantly more or less than 50% of aphids chose control plants over the treated plants. Using binomial generalized linear mixed-effects models (GLMMs) with the R package *lme4* (37), we tested for deviations from the null expectation by including -1 as a variable in GLMMs, effectively removing the model intercept. The resulting p-value indicates if the probability of aphids choosing control plants significantly varied from 50%. Date and experimental replicate were included as random effects. Isolate identity was added to the null model as an explanatory variable, and likelihood ratio tests were used to determine whether isolate identity significantly affected aphid choice compared to the null expectation. The package *emmeans* was used to obtain probabilities with confidence intervals from the models (38). To determine if significantly more than 50% of aphids demonstrated a preference for each strain, we compared binomial GLMMs with and without including strain as an explanatory variable.

The models are as follows: fixed effects ∼ random effects – 1

**Without including strain:**

cbind(AphidsControlPlants, AphidsOnBacteriaPlants) ∼ (1 | replicateTent/Date) - 1

**With strain as an explanatory variable:**

cbind(AphidsControlPlants,AphidsOnBacteriaPlants)∼ strain + (1|replicateTent/Date) -1

### Statistical analysis – Fitness experiments

To analyze aphid survival in the ecological trap, fitness, and fecundity assays, we used binomial generalized linear mixed-effects models (GLMMs) with the R package lme4 (37). Treatment was included as a fixed effect and experimental replicate (block) was included as a random intercept to account for non-independence among replicates. Survival and infection models were fit using the bobyqa optimizer to aid convergence (37). Data were processed with the tidyverse collection of R packages (39). Analysis code and raw data are available in the Dryad dataset DOI: 10.5061/dryad.w9ghx3g6s.

### Fecundity model

To estimate total reproduction per founder alate, a mathematical model using linear interpolation was constructed from data collected in the fecundity experiment. Linear functions were fitted in R to approximate daily survival and mean daily reproduction from measurements taken at 7-day intervals, with *x* representing day. The fitted linear functions are shown in Table 1.

**Table 1:** Fitted linear functions for approximating alate daily survival and mean daily reproduction.

| **Treatment** | **Daily Nymph Production (***P<sub>x</sub>***)** | **Daily Cumulative Survival (***S<sub>x</sub>***)** |
|---|---|---|
| Control | *P<sub>x</sub>* = 2.9721 + − 0.1146*x* | *S<sub>x</sub>* = 0.983 + −0.0351*x* |
| #220 | *P<sub>x</sub>* = 4.3503 + − 0.2361*x* | *S<sub>x</sub>* = 0.9058 + −0.0455*x* |

Using these functions, cumulative nymph production per founder alate (*F*) was estimated across eighteen days, ending at the point where linear extrapolation causes control survival to fall below zero. Pea aphid development and life span can vary with temperature; adult females reproduce for 20-40 days at 20°C, but most (∼80%) individuals die after just 25 days of reproduction (40, 41). In our laboratory conditions, pea aphids reach adulthood and reproduction at around 10 days and reproduce for up to 21 days. As we used newly molted alates in our experiments, the eighteen days included in the model represent most of an adult’s reproductive life span. Cumulative nymph production was calculated by multiplying predicted survival and predicted daily progeny to obtain daily fecundity (*SₓPₓ*), and summing across days:

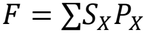

Predicted daily values for Pₓ, Sₓ, and cumulative fecundity (days 1–18) are provided in Table S2.

## Results

### Effects of diverse fluorescent Pseudomonas on alate aphid host selection

We tested the ability of nine diverse *Pseudomonas* with variable fluorescence color to influence alate aphid host plant selection. We found that fluorescent pseudomonads growing on plants did influence alate aphid behavior. Consistent with previous work on pea aphid nymphs, strain B728a was significantly avoided by dispersing alate aphids, with 73% of aphids choosing control plants on average (Fig. 1A; probability of choosing the control over B728a = 0.74, 95% CI = 0.55-0.87, z = 2.43, p = 0.015). An additional two *Pseudomonas* isolates (#215 and #204) also caused significant avoidance (Fig. 1A; probability of choosing the control over #215 = 0.64, 95% CI = 0.50-0.75, z = 1.97, p = 0.05; probability of choosing the control over #204 = 0.70, 95% CI = 0.56-0.81, z = 2.79, p = 0.005). Four isolates did not elicit a significant behavioral response, although two of these (#205 and #194) showed an average tendency towards avoidance (Fig. 1A). These results demonstrate that diverse fluorescent *Pseudomonas* can cause dispersing alate aphids to avoid plants.

**Figure 1:**
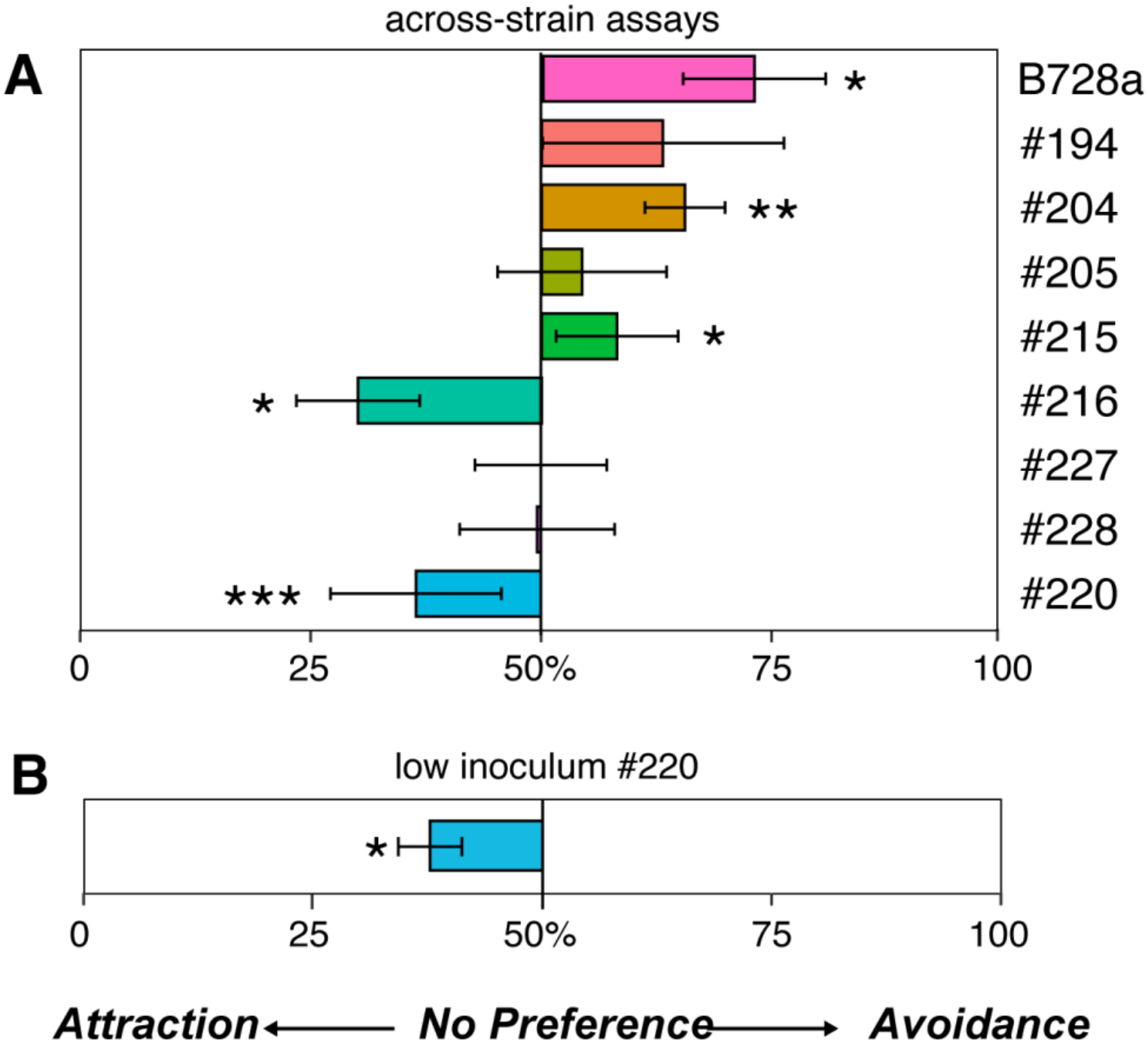
Plant selection preferences for alate aphids given a choice between bacterially-treated vs. control-treated plants. Bars show the percentage of aphids choosing control-treated plants and are oriented relative to 50% (no preference). Values above 50% therefore indicate avoidance of bacterially-treated plants, while values below 50% indicate attraction to bacterially-treated plants. Standard error for mean values and significance are shown (* p = 0.05, ** p = 0.01, *** p = 0.001). A) Mean percentage of alates selecting control-treated plants in across-strain assays when plants were treated with diverse pseudomonad isolates, indicated with strain numbers. B) Alate preference for control-treated plants when plants were treated with a low inoculum of isolate #220.

Surprisingly, plants with populations of two isolates (#216 and #220) were significantly preferred by alate aphids over control treated plants (Fig. 1A; probability of choosing the control over #216 = 0.35, 95% CI = 0.23-0.49, z = -2.14, p = 0.03; probability of choosing the control over #220 = 0.21, 95% CI = 0.12-0.35, z = -3.74, p = 0.0002). When these isolates were present on plants, an average of 64% (#220) and 70% (#216) of aphids selected bacterially treated plants rather than control plants. This shows that plant-associated bacteria can have previously unappreciated effects on aphid populations: in addition to deterring aphids, they can also encourage aphids to select certain host plants. Because this finding was surprising, we confirmed aphid attraction to plants treated with ecologically realistic bacterial densities. Even with a lower inoculum, pea aphid alates showed a significant mean attraction to #220-treated plants after 24 hours (Fig. 1B, 37.7% on control plants; GLM; χ2 = 6.61, p = 0.010). This level of attraction was very similar to that of the same isolate with a higher inoculation density (36% on control plants, Fig. 1A), suggesting that this finding is robust to bacterial population density variation. This demonstrates that *Pseudomonas* at reasonable field densities can influence aphid dispersal choices.

### Effects of attractive pseudomonads on aphid survival

The finding that some pseudomonads are attractive to aphids prompted us to question how aphid attraction to plants hosting populations of these bacteria would influence aphid fitness. Previous work found that both attractive *Pseudomonas* isolates, #216 and #220, can be virulent to aphids when introduced via artificial aphid diet, with #220 killing over 90% of aphids within 72 hours after oral exposure (9). On plants, these bacteria could be less virulent and ultimately may not influence aphid fitness. Alternatively, these attractive and pathogenic bacteria could create an ecological trap where aphids choose habitat that lowers their fitness. To determine if the attractive and highly virulent isolate #220 (9) could create an ecological trap, we tested if attraction to #220 impacted the fitness of aphids that selected plants with these bacteria.

Alates were allowed 24 hours to choose between bacterially treated and control plants before being restricted to their chosen plants for an additional four days. After five total days on chosen plants, neither alate survival nor reproduction differed between aphids on #220-treated versus control-treated plants (Fig. S2A, B; survival: GLMER; χ2 = 0.0092, p = 0.923, reproduction: LMER; F(1, 19.28) = 2.26, p = 0.149). This is consistent with death rates in a similar time frame after exposure to virulent strains *in planta* from previous work (7). However, infection rates were significantly higher in aphids from #220-treated plants than from control plants after five experimental days (Fig. 2; #220: 60%, Control: 10%; GLMER; χ2 = 0.7891296, p = 9.29E-5), indicating that the aphids were ingesting #220 cells during this time on plants. We observed low levels of infection (0-20%) in aphids sampled from control plants. No #220 bacterial contamination was detected on sampled control plants, suggesting that this infection is likely due to alate movement from #220 plants to control plants during the initial 24-hour period when aphids were unrestricted. These data show that attraction to plants with isolate #220 increased infection, which could decrease fitness and create an ecological trap.

**Figure 2.**
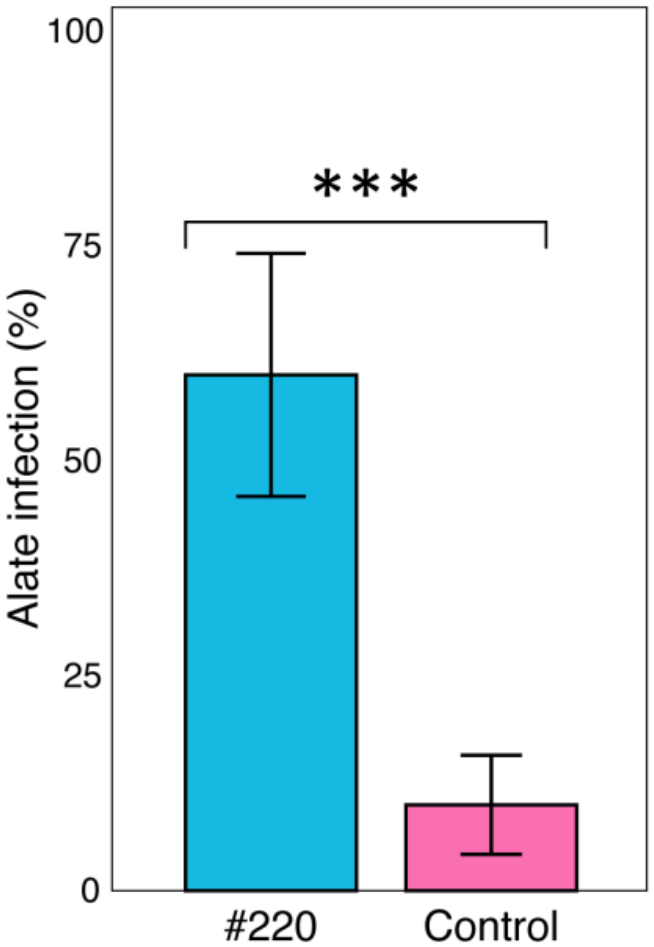
Proportion of infected alates by chosen plant treatment. Bars show mean percentage of alates infected after five days, with five alates sampled per experimental replicate. Standard error for mean values and significance are shown (*** p = 0.001).

To assess longer-term fitness effects of #220 on aphids, we conducted *in planta* fitness assays in which we measured alate survival and reproduction over eleven days. Alates were restricted to treated plants for five days, then transferred to new plants for an additional six days. This prevented alates from becoming overcrowded and allowed us to differentiate between the original alates and their progeny. Consistent with the ecological trap experimental data above (Fig. S2A), aphids exposed to #220-treated plants for five days showed no significant difference in mortality compared to controls at five days (Fig. 3; GLMER; χ2 = 0.3014, p = 0.583). Aphid reproductive rates also did not differ between treatments at either five or eleven days after exposure (Fig. S3; 5 days: LMER; p = 0.934, 11 days: LMER; p = 0.149). However, significantly more #220-exposed aphids died after eleven total days (five days of bacterial exposure) compared to control aphids (Fig. 3; #220: 31.5%, Control: 13.4%; GLMER; χ2 = 13.133, p = p = 0.00029), supporting the hypothesis that isolate #220 can negatively affect aphid fitness. Together, data showing aphid attraction to #220 and decreased aphid fitness after exposure to #220 demonstrate that this isolate can create an ecological trap.

**Figure 3.**
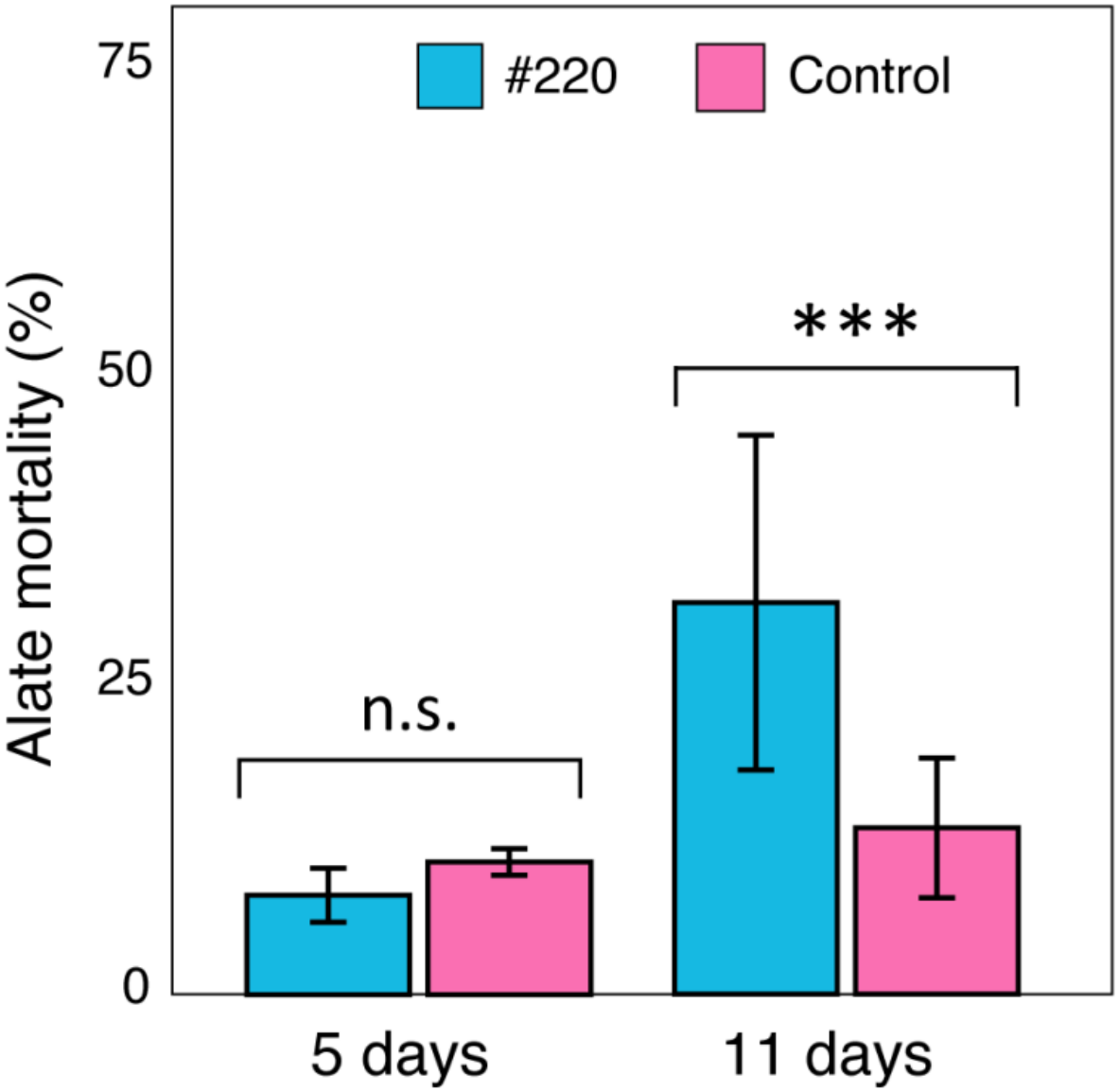
Average alate mortality by treatment across all blocks at five and eleven days in fitness experiments. Bars indicate the mean proportion of alates dead at each time point across all replicates, with standard error and significance shown (*** p = 0.001).

### Increased fecundity compensates for reduced alate survival

We hypothesized that changes in reproductive rates for #220-exposed aphids could be obscured by our pooled data above; because aphids were dying in the experiment, we did not have accurate individual reproductive rates. Therefore, to evaluate the effects of #220 on alate reproduction on an individual level, we performed fecundity assays using single founder alates. Alates were restricted individually to treated plants for a seven-day exposure period then transferred to new untreated plants until experiment end (13-14 days total). After each timepoint, exposure end and experiment end, alate survival and reproduction were recorded. We found that alates in both treatments began to die as they aged, consistent with their natural lifespan, but alates exposed to #220 died more rapidly than controls. Consistent with results from fitness experiments showing that exposure to #220 reduces alate survival (Fig. 3), survival of exposed aphids was significantly lower than that of control aphids at both the exposure end (#220: 58.8% survival; control: 73.8% survival; GLMER; χ^2^ = 3.972, p = 0.0462) and the experiment end (#220: 26.9% survival; control: 49.2% survival; GLMER; χ2 = 3.893, p = 0.04846) timepoints (Fig. 4A).

**Figure 4.**
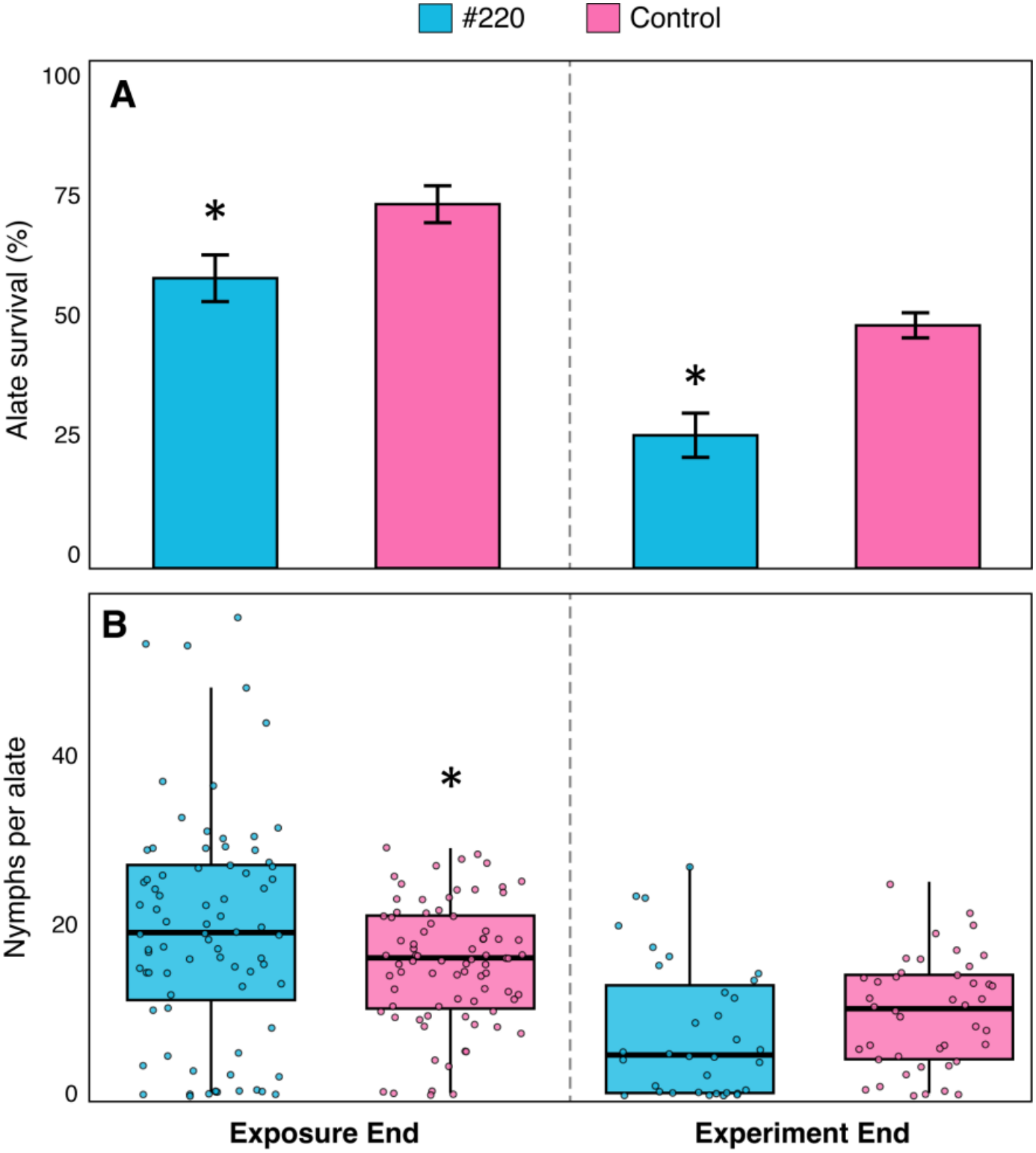
Individual alate survival (A) and reproduction (B) by treatment in fecundity experiments after seven days on bacterially-treated or control plants (Exposure End) and after an additional six or seven days on untreated plants (Experiment End). A) Percentage of starting aphids surviving for each time period, with standard error shown. B) Individual alate reproduction across all experiments, with median and quartiles shown. Jittered points show total nymphs produced by each individual alate per time period. Asterisks indicate significance (* p = 0.05).

Alates exposed to #220 produced significantly more nymphs during the first seven-day exposure period than control alates (Fig. 4B; #220: 18.9 19.0 nymphs/alate; control: 15.2 15.2 nymphs/alate; LMER; χ2 = 5.031, p = 0.0263). This increase in fecundity did not persist through the second experimental period. Between the end of exposure and the end of the experiment, the mean number of nymphs produced by control alates was higher than that of exposed alates. These data suggest that alates can transiently increase reproduction in response to pathogenic bacterial exposure, but they may not maintain this reproductive increase for longer than a week.

Because bacterially exposed aphids did not maintain increased fecundity beyond an initial reproductive spike, we used a modeling approach to assess whether this reproductive increase could compensate for an increased death rate. Modeling cumulative reproduction per founder alate by treatment, considering both survival and fecundity, indicates that alates on #220-treated plants produce very similar numbers of offspring per founder as those on control plants (Fig. 5; #220: 23.173 nymphs/founder; control: 23.974 nymphs/founder). These values were predicted across an 18-day period—the approximate remaining alate lifespan post-exposure. It is important to note that our model is based on data collected at seven-day intervals and used to extrapolate daily values of survival and fecundity. However, we do not expect that daily values would substantially change this result. These results suggest that the reproductive strategy of fecundity compensation can buffer the effects of pathogenic bacteria on overall aphid fitness.

**Figure 5.**
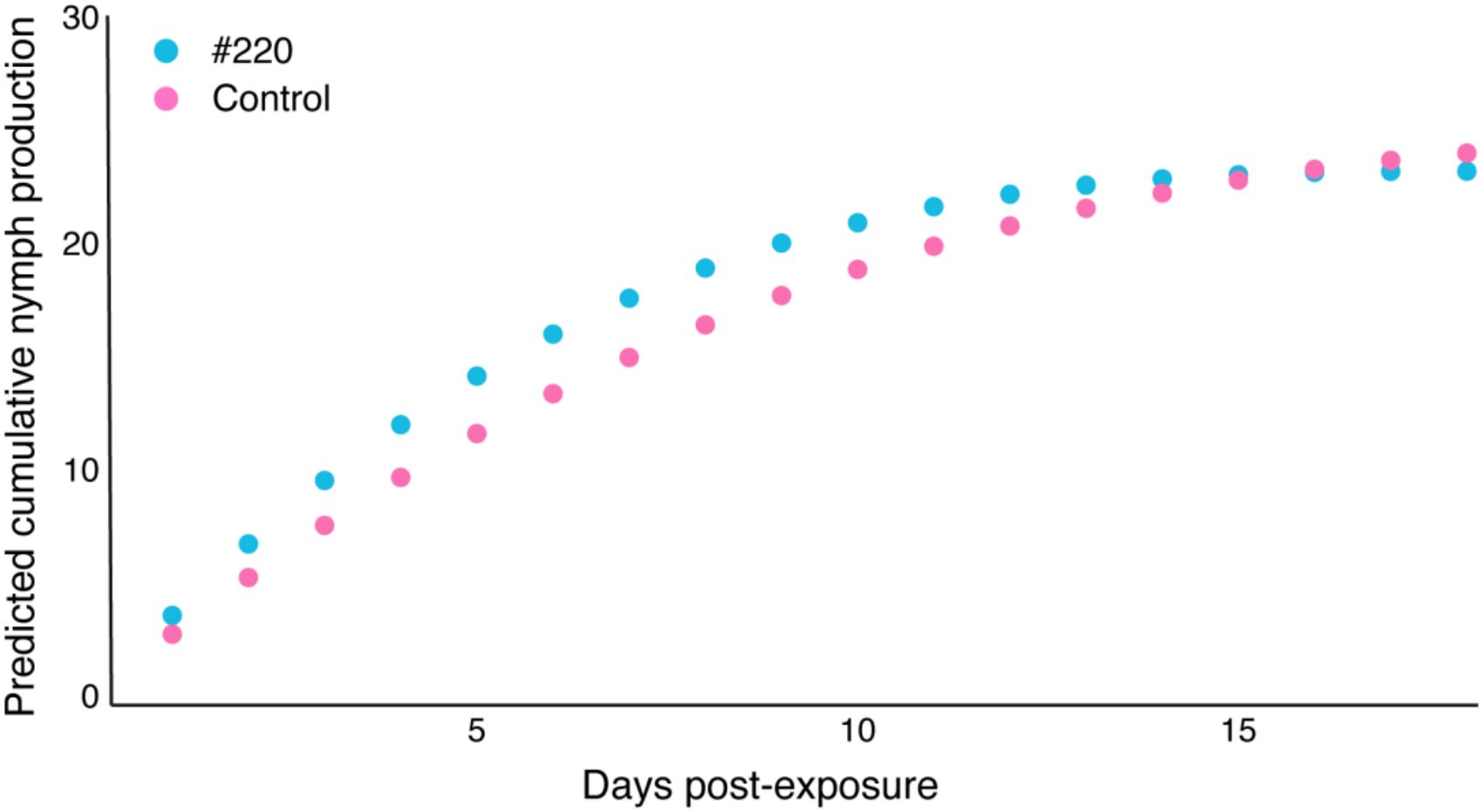
Model of predicted mean cumulative nymph production per alate exposed to *P. paralactis* #220 on plants vs. control alates. The cumulative means are calculated by multiplying the linear model for predicted daily cumulative survival by the linear model for predicted daily nymph production per treatment.

## Discussion

Here, we found that a virulent isolate of *P. paralactis* (#220) can create an ecological trap for dispersing pea aphids by attracting aphids to #220-colonized plants and subsequently reducing aphid survival. We found that over 50% of aphids that chose #220-colonized plants were infected with the bacteria within five days of exposure on plants (Fig. 2). Furthermore, within 11-14 days exposure to #220 more than doubled aphid mortality compared to control aphids, which were dying at the end of their natural life span under laboratory conditions (Fig. 3, 4A). Although a substantial decrease in an aphid’s reproductive lifespan would be expected to decrease fitness, we also found that pea aphids overcame this fitness cost through a transient increase in reproduction (Fig. 4B). This fecundity compensation response led to #220-exposed aphids having a very similar predicted reproductive rate, modeled across their reproductive life span, compared to control aphids (Fig. 5).

Fecundity compensation is a type of terminal investment in which individuals increase reproductive effort in response to cues indicating elevated mortality risk, such as pathogen infection (26, 35). Unlike immune responses to pathogens, which aim to extend lifespan and usually delay reproduction, fecundity compensation preserves fitness by prioritizing early reproduction, potentially at the expense of survival. Evolutionary models predict that fecundity compensation is most advantageous when pathogens exhibit high virulence and infection rates, as the likelihood of dying before reproducing is elevated (35). Soybean aphids and sorghum aphids both show transgenerational fecundity compensation in response to parasitic wasps, in which surviving offspring from parasitized aphids demonstrate increased fecundity (42, 43), and pea aphids can have fecundity responses to pathogenic bacteria (25, 26). Populations of pea aphids orally exposed to a virulent strain of *P. syringae* responded with earlier and increased fecundity in a dose-dependent manner (26). Hendry et al. (26) kept bacterially-exposed aphids in groups on plants, and therefore could not distinguish between individual aphid responses and population-level responses due to detecting stress in nearby infected aphids, a response which can be mediated by aphid alarm pheromones (25). Here, however, we show that aphids likely individually adjust fecundity due to exposure to pathogenic bacteria in their environment.

One caveat to this experiment is that because testing for aphid infection is destructive, we could not confirm that aphid mortality or increased reproduction was directly driven by individual infection. We attribute the decrease in alate survival following #220 exposure to infection because #220 is highly virulent (9) and infects at a high rate (Fig. 2). We found that 60% of aphids that were restricted to #220-treated plants became infected within five days (Fig. 2). We therefore assume that a relatively high proportion of aphids exposed to #220 for seven days in our fecundity experiments were also likely infected. Thus, the observed increases in fecundity were likely due to infection, not simply exposure. We did find variation in reproduction across aphids exposed to #220. For example, although median nymph production per alate after seven days was similar between treatments, #220-exposed aphids skewed towards higher reproduction in this time period. Almost half (41%) of #220-exposed aphids produced more nymphs than 75% of control-treated aphids (Fig. 4). This reproduction variability could be driven by variation in infection across individual aphids.

An additional limitation is that we restricted aphid movement between treatments in our fitness and fecundity experiments. This may not be realistic, as aphids may have chosen to leave plants with virulent bacteria if they were not restricted. A small proportion (10%) of alates that were observed on control plants after 24 hours tested positive for *Pseudomonas* infection. We hypothesize that these aphids initially landed on #220-treated plants and subsequently moved to control plants in the 24 hours before movement restriction. This suggests that in nature aphids drawn to plants with attractive bacteria could protect themselves by leaving the plant. Future work is necessary to understand how frequently aphids leave plants in response to bacterial colonization of plants. Our study was also limited to the reproductive life of one aphid generation. Future multigenerational experiments could test whether the fitness costs of *Pseudomonas* exposure are consistently offset by fecundity compensation.

Given the high reproductive potential of aphids, their relatively short life span, and their reduced immunological responses (44), aphids may often invest in reproduction over immunological pathogen defenses (26, 45). However, aphids exposed to pathogenic bacteria via a stab wound showed variation in reproductive responses across clonal lines, with some lines accelerating reproduction and others reducing reproduction (35). This suggests potential roles for aphid genetic background or exposure route to modify fecundity responses to pathogenic bacteria. Our results demonstrate that a fecundity compensation response can increase the fitness of pea aphids naturally infected with *Pseudomonas* on plants. Fecundity compensation may therefore play a role in mediating the effects of pathogenic environmental bacteria on aphids in nature, particularly those that are attractive.

We found that diverse fluorescent *Pseudomonas* on plant surfaces can elicit a range of behavioral responses from alate aphids, from avoidance to attraction. A third of the isolates tested here were significantly avoided by alate aphids (Fig. 1A). This is consistent with earlier work on aphid nymphs (19) and demonstrates for the first time that bacteria on plants can influence host choice of dispersing aphids. One of these avoided isolates was the strain *P. syringae* pv. *syringae* B728a, which was previously found to be avoided by 63% of aphid nymphs preferring control leaflets to bacterially treated leaflets, specifically due to bacterial fluorescence (19). Here, we used a different experimental procedure in which whole plants were treated rather than leaflets, and alate aphids were tested instead of nymphs. We found that 73% of alates avoided plants treated with *P. syringae* pv. *syringae* B728a. This increase in avoidance compared to past work could be due to fluorescence being more easily detectable when bacteria are present across the whole plant, or due to differences in preferences between nymphs and alates (20). Other avoided isolates include #215, which is a *P. syringae* isolate like B728a and other previously tested strains (19), and the *P. rhodesiae* isolate #204 (Figure 1A, Table S1). *P. rhodesiae* has been shown to be plant growth promoting and protective against plant pathogens (Mehlferber et al., 2023; Romero et al., 2016), indicating that some broadly plant-beneficial taxa may also deter aphid pests.

Surprisingly, *P. putida* isolate #216 and *P. paralactis* isolate #220 were both attractive to alates (Figure 1A). Although we did not confirm here that attraction was mediated by fluorescence, these isolates were previously found to produce highly green-biased fluorescence in culture (9). Previous work showed that pyoverdine from strain B728a causes leaves to be more blue than control or nonfluorescent bacteria-treated leaves. Nymphs were also found to avoid leaves with blue fluorescence (19), consistent with known aphid sensory biases against the color blue (20). This suggests that attraction may similarly result from sensory bias; aphids are attracted to the color green due to their need to find host plants (21) and additional green emissions from bacterial fluorescence could trigger this bias. Together these findings set up a potential dichotomy where blue fluorescence is avoided and green fluorescence is attractive. This will require future work to confirm. Additionally, we did not test here that attraction was due to visual cues alone, as has been shown for avoidance, so we cannot rule out a role for other sensory modalities in alate attraction. For example, attractive bacterial isolates could be influencing plant physiology to mediate alate attraction, or the isolates themselves produce attractive volatiles.

To our knowledge, no studies have linked bacterial visual cues to the formation of ecological traps for insects. Ecological traps are frequently driven by anthropogenic change occurring over a faster time scale than animals can adapt to (31, 32). For example, some insects, such as mayflies, use polarized light as a cue to identify suitable habitat. Asphalt can mimic this cue and lead mayflies to oviposition in unsuitable habitat (46). However, our results are conceptually similar to the typical usage of the term ecological trap because visual cues, presumably related to aphid sensory biases used to find host plants, underlie aphid behavioral responses to bacteria. In previous work, we found that avoidance of blue fluorescence could be adaptive because it protected aphids from infection by more virulent *Pseudomonas* (19). However, the finding that some pseudomonads can also attract aphids suggests that this behavior is not adaptive because it could decrease aphid fitness. We speculate that aphids cannot evolve to avoid green-fluorescent bacteria, as attraction to green is necessary for finding host plants. Therefore, although the presence of green-fluorescent bacteria in the environment is not a recent change, as is frequently seen with ecological traps, aphids would still be constrained in their ability to adapt by avoiding green bacterial cues.

Abiotic environmental factors, rather than biotic interactions, are typically studied for their potential to create ecological traps (47). Microbial volatiles are known to create cues that influence insect behavior (48), but have rarely been described as ecological traps. Limited previously published examples come from mosquito ecology. Microbially produced semiochemicals that would typically be used by mosquitos to find oviposition sites or human hosts can attract female mosquitoes to cheese or rotting plant material while reducing larval survival (47, 49). Our results suggest that microbial traps, as well as the types of sensory cues that underlie them, may be more common than previously appreciated.

The behavioral and fitness effects of plant-associated *Pseudomonas* on alate aphids could have important consequences for plant health, as alates are the typical dispersing life stage and have the largest impact as disease vectors for plant viruses (17, 27). We note that plant pathogenic viruses can themselves influence aphid dispersal behavior and host preference (50, 51). Future work will need to determine if our results remain consistent with virally infected plants and aphids. For herbivorous insects such as aphids, host plant choice simultaneously determines habitat quality, nutritional resources, and reproductive success. Aphid–bacteria interactions that influence aphid host choice, fitness, or reproduction therefore represent a promising area for potential crop protection and aphid pest control.

## Author Contributions

TAH conceived of this work and designed the research plan. KLH performed aphid choice assays. ZR performed ecological trap assays and fitness assays. GLP performed fecundity assays. KLH, ZR, and GLP performed statistical analyses. KLH and ZR wrote the manuscript draft and TAH edited the manuscript. All authors read and approved of the manuscript.

## Acknowledgements

Thanks to Lynn Johnson and Erika Mudrak at the Cornell Statistical Consulting Unit for advice on various statistical approaches. This work was supported by the USDA National Institute of Food and Agriculture Hatch project no. 1020929 and USDA National Institute of Food and Agriculture Multistate project NE2332 through award no. 189800. Support to KLH came from the Cornell SUNY Provost Diversity Fellowship.

