## Supplementary material for "Increased aphid fecundity compensates for a microbially-mediated ecological trap": Fig. S


**Index:**


Supplementary Figures S1 – S3

Supplementary Table Captions S1 – S2

Supplementary References

### Supplementary Figures:

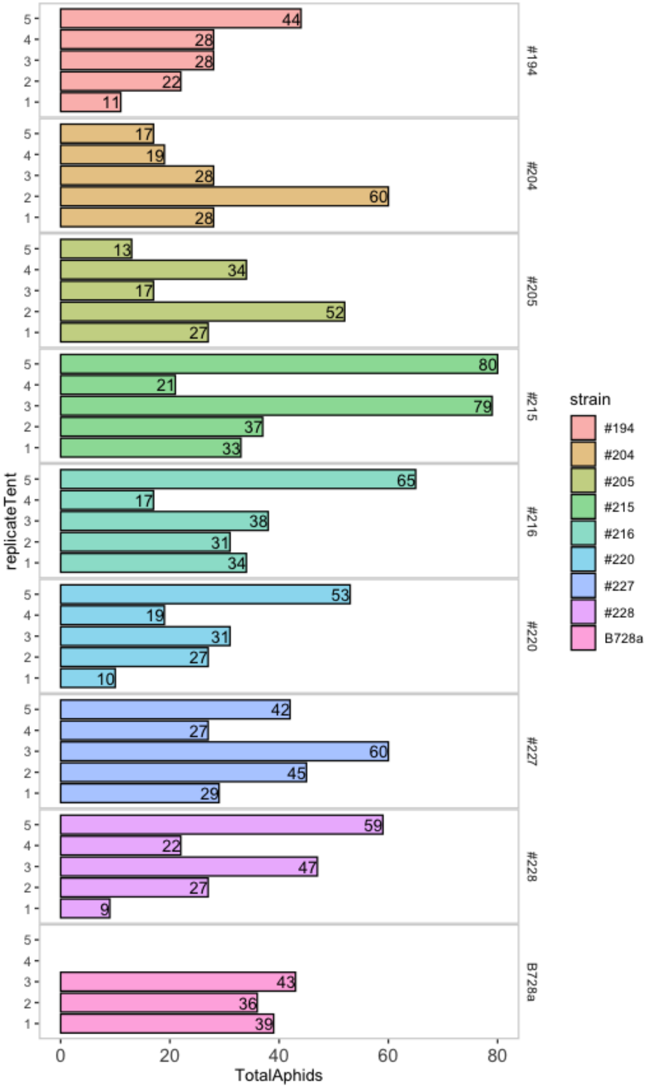



**Figure S1.** Total alate aphids participating in each replicate across-strain assay for each bacterial isolate tested. Mean aphids per experiment was 34.

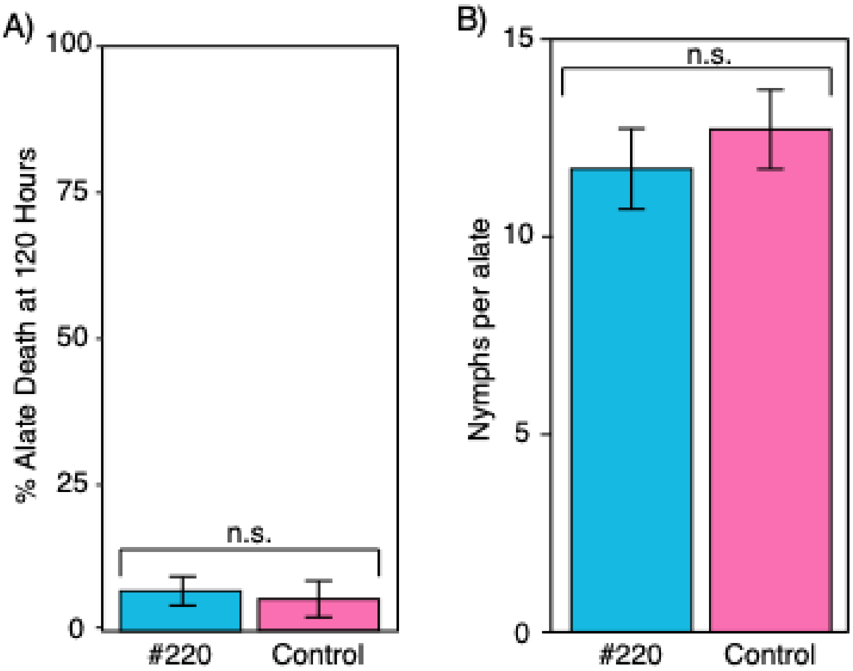


**Fig. S2.** Alate mortality and reproduction on selected host plants. **(A)** Alate mortality by host plant treatment. Bars show mean percentage of alates dead five days after host plant selection. **(B)** Mean alate reproduction by host plant treatment. Bars show mean nymphs produced per alate five days after host plant selection, calculated by dividing nymphs produced per host plant by alates per plant at the beginning of the experiment. Standard error for mean values and significance are shown (n.s $p > 0.05$).

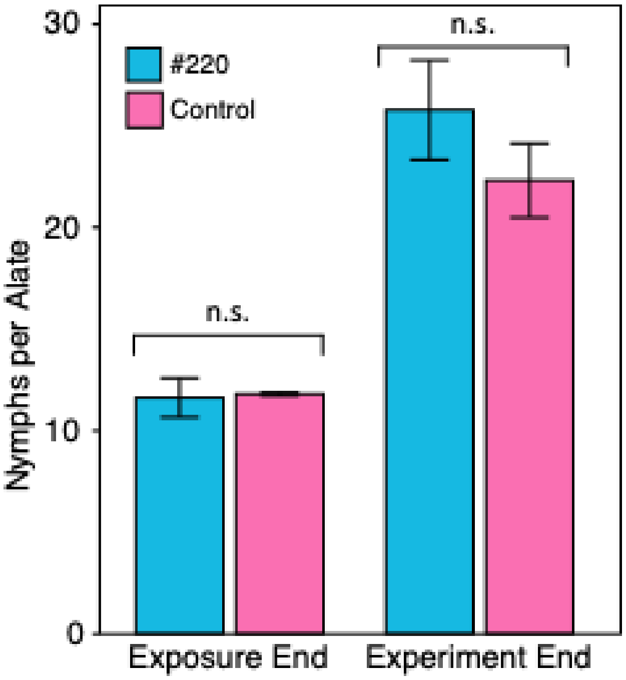


**Fig. S3.** Alate reproduction after restriction to host plants by treatment. Bars show mean nymphs produced per alate after five and eleven days post-exposure, calculated by dividing nymphs produced per host plants by alates per plant at the sampling time. Standard error for mean values and significance are shown (n.s $p > 0.05$).

#### Supplementary Tables:

**Table S1:** Bacterial strains for behavioral assays. Fluorescence values are from Herr et al. (1). Higher UV reflectance values indicate lower intensity fluorescence.

**Table S2.** Fecundity model daily values for $P_x$, $S_x$, and cumulative fecundity (days 1–18)
